# Regulatory T cell insufficiency licenses CD8^+^ T cell-mediated skin inflammation during *Staphylococcus aureus* colonization

**DOI:** 10.64898/2026.12.12.773609

**Authors:** Tej Pratap Singh, Andrew Hart, Claudia Gonzalez-Lombana, Anabel Zabala, Daniel P Beiting, Elizabeth A Grice, Phillip Scott

## Abstract

*Staphylococcus aureus* can colonize the skin without causing inflammation but, under certain conditions, drives severe tissue pathology. Although we previously revealed that Foxp3^+^ regulatory T cells (Tregs) restrain type-1 immune responses to *S. aureus*, but the cellular mediators of skin pathology during Treg paucity remain undefined. Here, we show that CD8^+^ T cells mediate this pathology. These CD8^+^ T cells accumulated in the skin, produced IFN-γ and granzymes, and their depletion reduced the skin inflammation. CITE-seq and high-dimensional flow cytometry revealed NKG2D expression on these cells, and systemic NKG2D blockade reduced their accumulation, effector responses, and skin pathology. Moreover, *S. aureus* colonization exacerbated the CD8⁺ T cell-mediated skin pathology in cutaneous leishmaniasis during Treg loss and was attenuated by NKG2D blockade. These findings implicate a mechanism by which *S. aureus* drives skin pathology during Treg insufficiency and identify NKG2D as a potential therapeutic target in *S. aureus*-associated skin diseases.

## INTRODUCTION

Foxp3⁺ regulatory T cells (Tregs) are essential for maintaining immune tolerance at barrier surfaces, where host tissues are continuously exposed to commensal and pathogenic microbes ^1–3^. In the skin, Tregs restrain excessive inflammation, promote tissue repair, regulate epithelial and stromal cell responses, suppress IFN-γ-producing effector cells, limit proinflammatory macrophage activation, and restrain CD8 T cell activity ^1,2,4–10^. Our previous studies revealed that the outcome of *S. aureus* colonization in skin is strongly shaped by Treg-mediated immune regulation ^11^. In Treg-sufficient mice, topical *S. aureus* colonization induced a controlled IL-17-associated response with limited pathology. In contrast, depletion of Foxp3⁺ Tregs shifted the response toward IFN-γ-driven inflammation, impaired bacterial control, and increased accumulation of inflammatory CD4 and CD8 T cells in the skin ^11^. Similarly, in human cutaneous leishmaniasis (CL) lesions, reduced *FOXP3* expression was associated with increased *S. aureus* burden, elevated IFN-γ and cytotoxic-associated gene expression and cell death, delayed healing, and treatment failure ^11^. These observations raise the possibility that Treg insufficiency allows *S. aureus* to amplify pathogenic immune responses within CL lesions. However, the cells that are promoting this increased pathology are unknown.

Cutaneous infection with the leishmania parasite disrupts the commensal skin microbiota, often leading to bacterial dysbiosis, exaggerated inflammation, and impaired lesion healing ^12–16^. *Staphylococcus aureus* is frequently detected in CL lesions, and its abundance correlates with delayed lesion resolution, increased disease severity, and poor treatment outcomes ^11,13,17–19^. In addition, in *Leishmania*-infected skin, *S. aureus* colonization enhanced IL-1β and IL-17 expression, increased neutrophil recruitment, and exacerbated lesion pathology ^13,17–19^. These observations suggest that secondary colonization by *S. aureus* is not merely a consequence of tissue damage but actively shapes the inflammatory microenvironment of CL lesions.

Cytotoxic CD8 T cells are important drivers of tissue pathology in CL. In murine models of *Leishmania* infection, CD8 T cells promote lesion progression through inflammatory and cytotoxic effector programs, while human CL lesions with severe or non-healing disease show enrichment of cytotoxic gene signatures, including granzymes, perforin-associated molecules, IFN-γ, and activating receptors ^20–28^. These responses have traditionally been interpreted as parasite-driven. However, CL lesions are complex inflammatory niches in which parasite infection, barrier disruption, tissue damage, and microbial dysbiosis occur simultaneously. Thus, whether cytotoxic CD8 T cell pathology is driven solely by *Leishmania* infection or is amplified by lesion-associated pathobionts such as *S. aureus* remains unresolved.

Here, we show that *S. aureus* promotes CD8 T cell-mediated skin inflammation when Treg regulation is impaired. Although topical *S. aureus* colonization induced minimal CD8 T cell activation in intact skin, Treg-deficient or Treg-low conditions unleashed an inflammatory CD8 T cell response characterized by co-expression of IFN-γ, granzyme A (GZMA), granzyme B (GZMB), and the activating receptor NKG2D. Functionally, NKG2D blockade reduced CD8 T cell activity and ameliorated skin inflammation, whereas perforin was dispensable for pathology. In *S. aureus*-colonized, *Leishmania*-infected mice, impaired Treg regulation similarly amplified CD8 T cell inflammation in an NKG2D-dependent manner. Together, these findings identify a Treg-controlled pathway through which *S. aureus* drives pathogenic CD8 T cell responses in the skin. Rather than acting only through IL-17-associated inflammation, *S. aureus* can induce an NKG2D-dependent inflammatory program when Treg-mediated regulation is compromised. This mechanism links microbial dysbiosis to CD8 T cell-mediated tissue damage and provides insight into how pathobionts shape immunopathology in CL and other microbiota-associated inflammatory skin diseases.

## RESULTS

### *S. aureus* induces inflammatory CD8 T cells in the skin

We previously demonstrated that topical application of *S. aureus* on uninjured skin induces a dominant IL-17 response and some IFN-γ with minimal skin inflammation, while depletion of Tregs leads to more severe inflammation, increased IFN-γ levels, and decreased IL-17 ^11^. Using the same *S. aureus* strain, we extended these findings and observed that *S. aureus* not only induces IL-17 and IFN-γ expression by CD90^+^ cells in the skin, but also some granzyme **(Fig. 1A, and S1)**. As we had previously demonstrated that Tregs control the balance of IFN-γ and IL-17 in the skin of *S. aureus*-treated mice ^11^, these findings prompted us to ask whether Treg depletion also enhances the cytotoxic inflammatory activity in the skin. *Foxp3^DTR/DTR^* mice were treated with diphtheria toxin (DT) to transiently deplete Foxp3 Treg cells ^9^. Consistent with our previous findings, this led to a marked increase in IFN-γ and a concomitant reduction in IL-17 levels expressed by CD90^+^ cells **(Fig. 1B,C)**. Treg depletion also resulted in an increased expression of cytotoxic molecules, including GZMA and GZMB, when compared to mice without Treg depletion **(Fig. 1B,C, and S2)**. To identify the cellular sources of granzymes, we performed cluster analysis of CD90⁺ cells from the skin of Treg-depleted, *S. aureus*-treated mice **(Fig. 1D)**. This analysis revealed five distinct clusters: ILCs, γδ T cells, CD4⁺ T cells, CD8⁺ T cells, and CD4⁻CD8⁻ double-negative (DN) T cells. IL-17 was primarily produced by γδ T cells, CD4⁺ T cells, and DN T cells.

**Figure 1:**
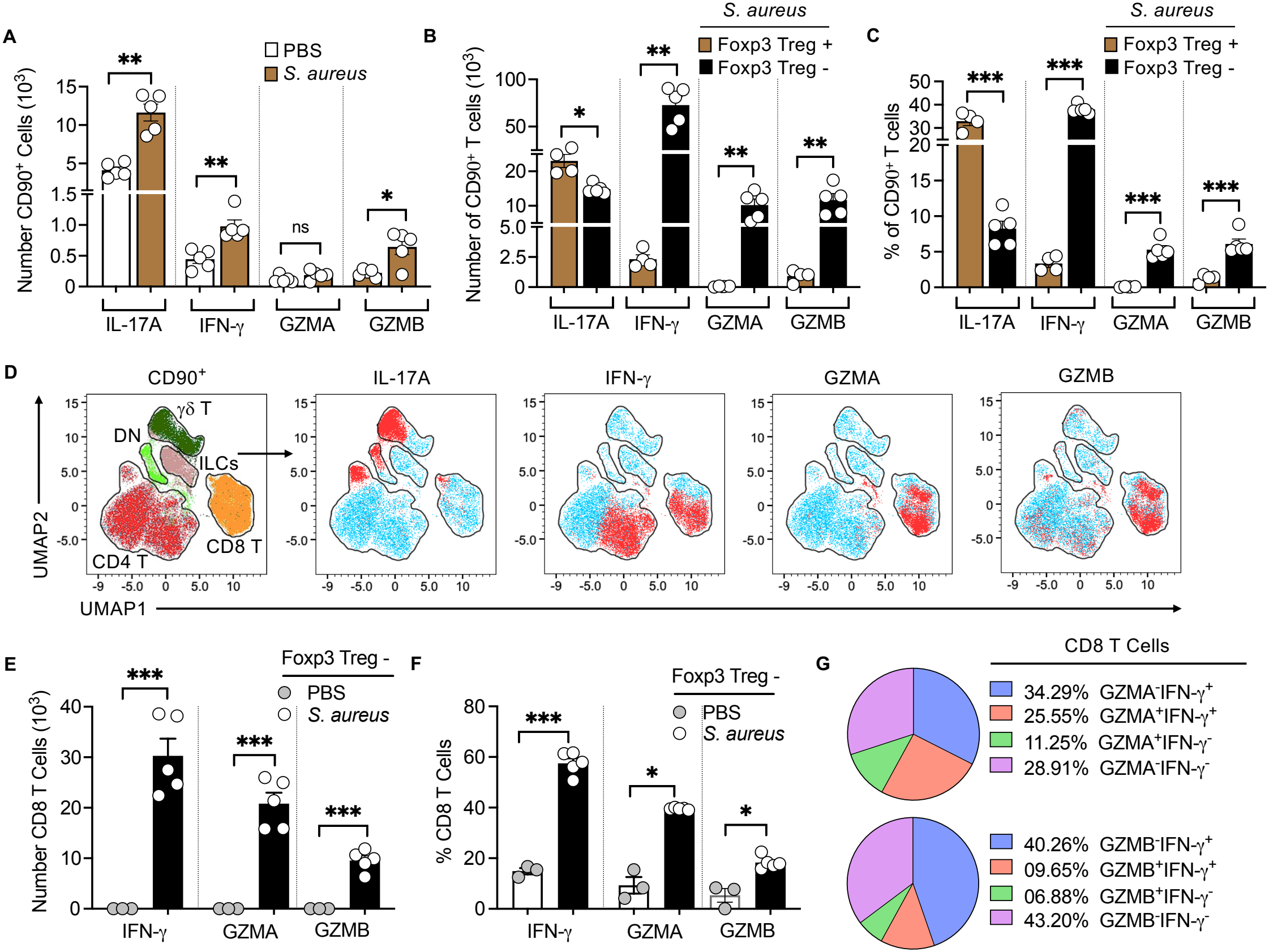
*S. aureus* induces GZM– and IFN-γ-producing CD8 T cells in the skin. (**A**) B6 wild-type (WT) mice were treated topically in uninjured skin with *S. aureus* for 4 days, and at day 10 from the first treatment, mice were euthanized for immune cell analysis. Flow cytometry quantified IL-17A, IFN-γ, GZMA, and GZMB in CD45^+^CD90^+^ cells. Mean ± SEM from one experiment representative of two, with five mice per group. **(B,C)** WT and *FOXP3^DTR/DTR^* mice were treated topically on intact skin with *S. aureus* for 4 days, and at day 10 from the first treatment, mice were euthanized for immune cell analysis. Diphtheria toxin (DT) was injected at day 0 and 4; DT treatment led to depletion of Treg cells in *Foxp3^DTR/DTR^* mice (Foxp3 Treg –) but not in WT mice (Foxp3 Treg +). Number and percent of IL-17A, IFN-γ, GZMA, and GZMB were quantified by flow cytometry in CD45^+^CD90^+^ cells in both groups. Mean ± SEM from one experiment representative of two, with four to five mice per group. **(D)** Flow-cytometry UMAP clustering of CD90^+^ cells from Foxp3 Treg – mice treated with *S. aureus* to identify IL-17A, IFN-γ, GZMA and GZMB production from T cells and ILCs. From one experiment, representative of two experiments with a total of four mice per group. **(E)** Number of IFN-γ, GZMA, and GZMB from CD8 T cells in Foxp3 Treg – mice treated with *S. aureus* or PBS control. Mean ± SEM from one experiment, representative of two, with five mice per group. **(F)** Percent of IFN-γ, GZMA, and GZMB from CD8 T cells in Foxp3 Treg – mice colonized with *S. aureus* or PBS control. Mean ± SEM from one experiment, representative of two, with five mice per group. **(G)** Percent of CD8 T cells co-producing granzymes and IFN-γ or alone. From one experiment, representative of two with five mice per group. *p < 0.05, **p < 0.01, and ***p < 0.001. “ns” denotes not significant. Significant P values by two-tailed unpaired Student’s t test with Welch’s correction are indicated in the figure.

IFN-γ was mainly produced by CD4⁺ and CD8⁺ T cells. However, GZMA and GZMB expression was primarily restricted to CD8⁺ T cells **(Fig. 1D, and S2)**. We assessed the numbers of IFN-γ, GZMA, and GZMB-producing CD8⁺ T cells in *S. aureus*-treated mice lacking Foxp3⁺ Treg cells compared to PBS controls. All effector responses, both in frequency and absolute numbers, were increased in *S. aureus*-treated mice compared with PBS-treated controls lacking Foxp3⁺ Treg cells. **(Fig. 1E,F)**. Notably, the majority of CD8⁺ T cells expressing GZMA and GZMB also produced IFN-γ **(Fig. 1G)**. Taken together, these results demonstrate that *S. aureus* elicits robust CD8 T cell-mediated cytotoxic responses and increased IFN-γ in the skin in the absence of Treg cells, suggesting that CD8 T cells may be the primary cells driving the development of inflammation when Tregs are limited.

### CD8 T cells drive inflammation in the skin

To determine whether the skin inflammation observed in the context of *S. aureus* and Foxp3^+^ Treg cell depletion was mediated by CD8 T cells, we depleted CD8^+^ T cells in Treg-depleted mice that had been topically treated with *S. aureus* (**Fig. 2A**). Depletion of CD8 T cells significantly reduced skin inflammation, indicating a key role for CD8 T cells in driving *S. aureus*-dependent immunopathology in Treg-depleted mice (**Fig. 2B**). Interestingly, depletion of CD8 T cells did not change the *S. aureus* burden in the skin (**Fig. 2C**). These findings indicate that Tregs limit CD8 T cell-dependent pathology.

**Figure 2:**
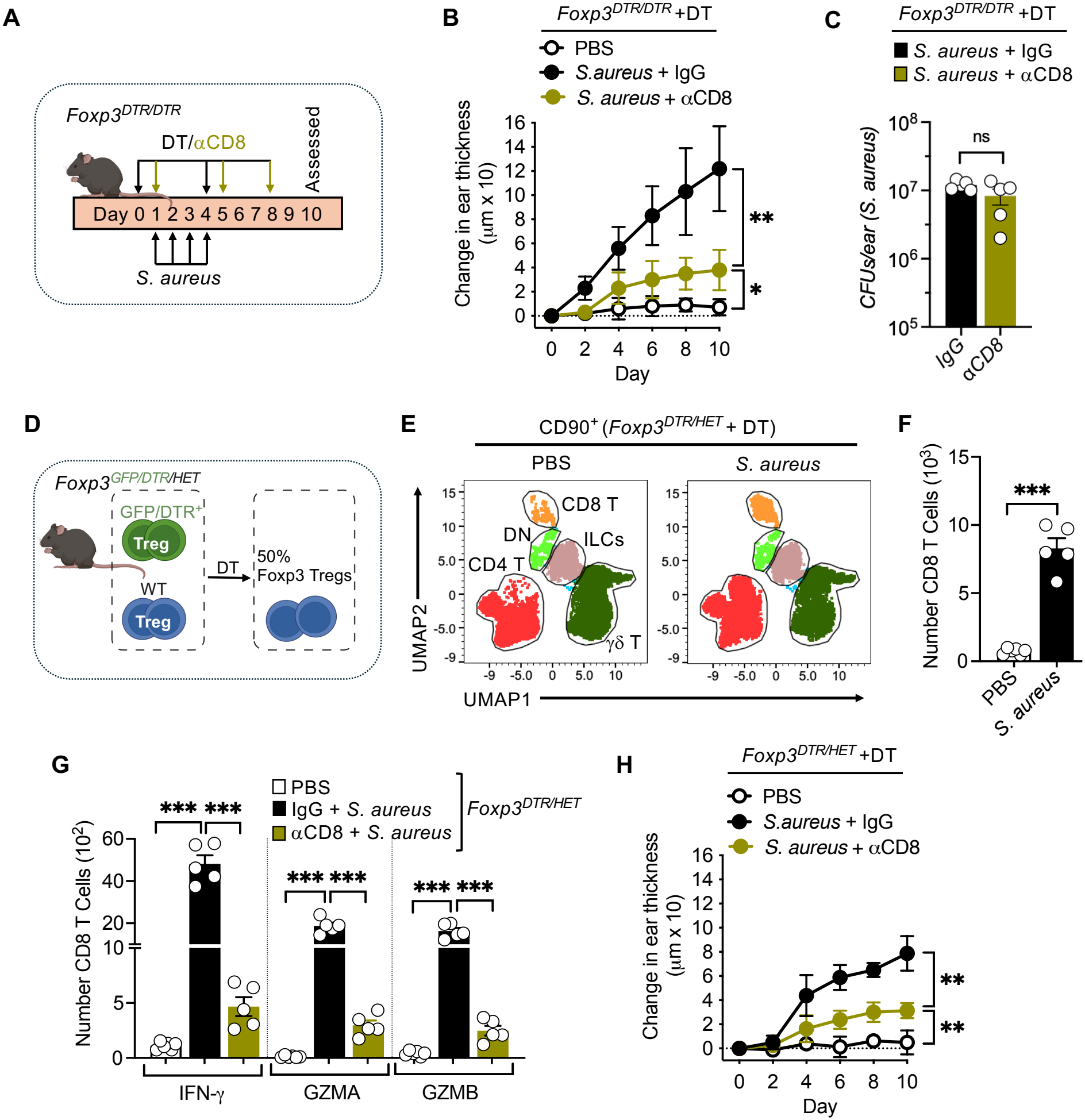
*S. aureus* drives CD8 T cell-dependent inflammation in the skin. (**A**) *FOXP3^DTR/DTR^* mice were treated topically on intact skin with *S. aureus* for 4 days, and at day 10 from the first treatment, mice were euthanized for immune cell analysis. Diphtheria toxin (DT) was injected at day 0 and 4; DT treatment led to depletion of Treg cells in *Foxp3^DTR/DTR^* mice (Foxp3 Treg –). αCD8 or IgG antibody was injected on days 1, 5, and 8. **(B)** Change in ear thickness of Foxp3 Treg – mice treated with *S. aureus* or PBS control, and treated with IgG or αCD8. Mean ± SD from one experiment, representative of two, with five mice per group. Representative of two experiments with a total of five mice in each group. **(C)** *S. aureus* colony-forming units (CFUs) from skin of Foxp3 Treg – mice treated with *S. aureus* and with IgG or αCD8. Mean ± SEM from one experiment, representative of two, with five mice per group. **(D)** *Foxp3^DTR/HET^* female mice were treated topically in uninjured skin with *S. aureus* for 4 days, and at day 10 from the first treatment, mice were euthanized for analysis. Diphtheria toxin (DT) was injected on days 0 and 4; DT treatment led to 50% depletion of Treg cells. **(E)** Flow cytometry UMAP clustering of CD90^+^ cells in PBS and *S. aureus*-colonized *Foxp3^DTR/HET^* mice treated with DT. Representative of two experiments with a total of five mice in each group. **(F)** Number of CD8 T cells in PBS and *S. aureus*-colonized *Foxp3^DTR/HET^* mice treated with DT. Mean ± SEM from one experiment, representative of two, with five mice per group. **(G)** Number of CD8 T cells producing IFN-γ, GZMA, and GZMB in the skin of DT-treated *Foxp3^DTR/HET^* mice treated with *S. aureus* or PBS control. Mean ± SEM from one experiment, representative of two, with five mice per group. **(H)** Change in ear thickness in *Foxp3^DTR/HET^* mice treated with *S. aureus* and with IgG or αCD8. Mean ± SD from one experiment, representative of two, with five mice per group. Representative of two experiments with a total of five mice in each group. *p < 0.05, **p < 0.01, and ***p <0.001. Significant p-values by two-tailed unpaired Student’s t-test with Welch’s correction.

We next asked whether a partial reduction in Tregs, similar to the lower levels observed in some conditions such as cutaneous leishmaniasis, would also enhance CD8 T cell-mediated pathology ^11^. To test this, we used female *Foxp3^DTR/HET^* mice, in which DT treatment reduces Foxp3^+^ Tregs by ∼50% ^5^ **(Fig. 2D)**. This provides a model for studying the contribution of CD8 T cells under conditions of partial Treg cell depletion ^5,11^. Consistently, partial reduction of Foxp3^+^ Treg cells in *Foxp3^DTR/HET^* mice led to increased CD8^+^ T cells following *S. aureus* treatment (**Fig. 2E,F**). Moreover, the heightened skin inflammation and increased IFN-γ, GZMA, and GZMB observed in *S. aureus*-treated and Treg-reduced *Foxp3^DTR/HET^* mice were significantly attenuated by αCD8 treatment (**Fig. 2G,H**). These findings suggest that even with a moderate reduction in Tregs, CD8 T cells can promote skin inflammation during *S. aureus* colonization.

### CITE-seq analysis identifies cytotoxic and inflammatory programs in CD8 T cells

To further understand the impact of *S. aureus*-driven inflammation in the absence of Foxp3 Treg cells, we performed CITE-seq analysis on the samples obtained from Foxp3 Treg cell-depleted *S. aureus*-treated and untreated mice (**Fig. 3A**). We identified a total of eight distinct clusters in DT-treated *Foxp3^DTR/DTR^* mice (**Fig. 3B and S3A**). These clusters were significantly expanded in Treg-deficient and *S. aureus*-treated mice (DTSa) compared to Treg-depleted only (DT) (**Fig. S3A**), consistent with the heightened inflammation that occurs in the absence of Treg-mediated regulation and *S. aureus* colonization.

**Figure 3:**
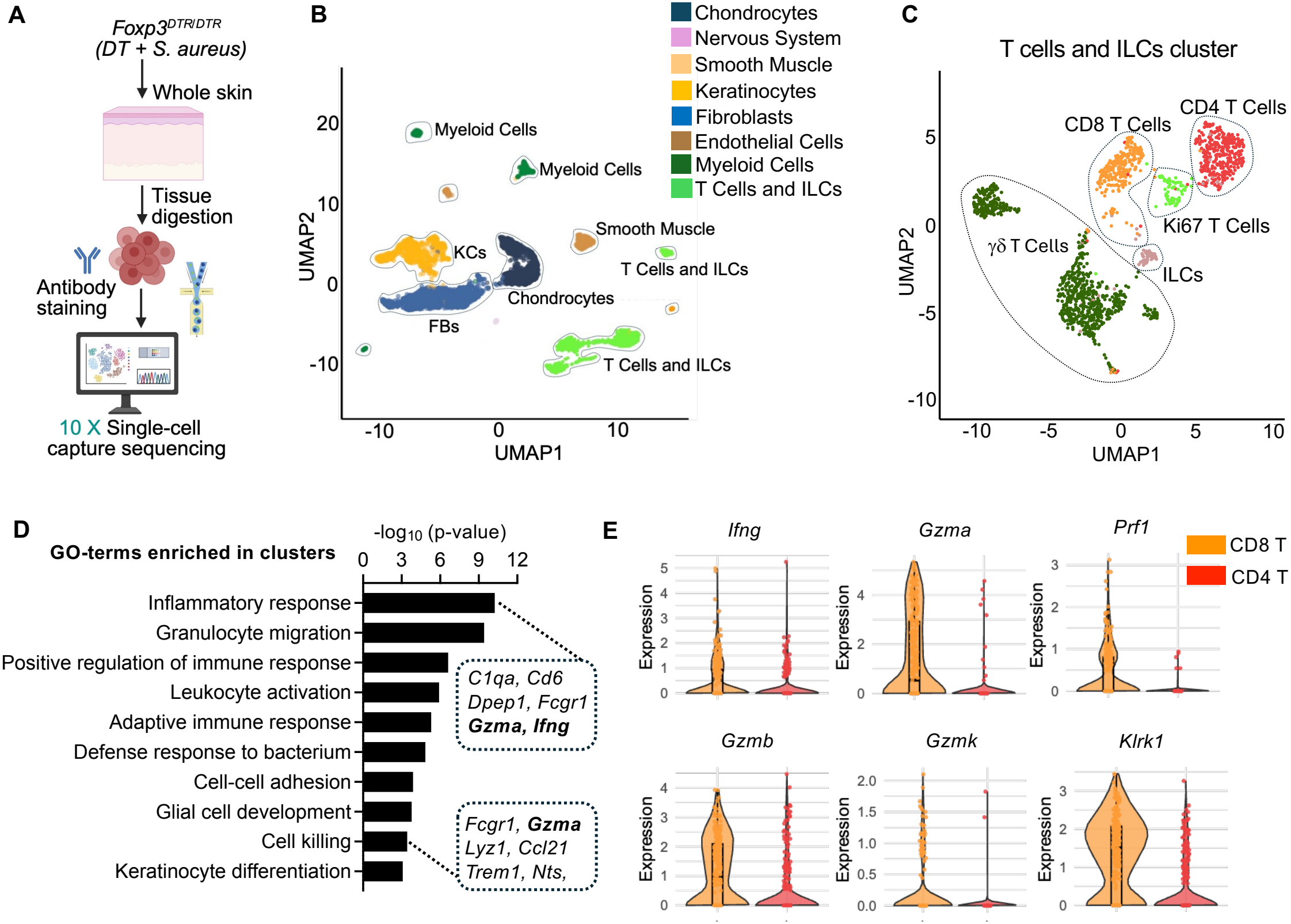
CITE-seq identifies cytotoxic and inflammatory features in CD8 T cells. **(A)** *Foxp3^DTR/DTR^* mice were treated topically in uninjured skin with *S. aureus* for 4 days, and at day 10 from the first treatment, mice were euthanized for CITE-seq. DT was injected at days 0 and 4; DT treatment led to depletion of Treg cells in *Foxp3^DTR/DTR^* mice. A single-cell suspension was prepared from ear skin for antibody staining and single-cell sequencing using 10X Genomics. **(B)** UMAP analysis of protein and RNA to identify the immune and non-immune cell clusters in the skin of *S. aureus*-colonized Foxp3 Treg – mice. **(C)** Re-clustering of T cells and ILCs, as identified in B, to further identify the CD4 T, CD8 T, γδ T cells, ILCs, and CD4^-^CD8^-^Ki67^+^ T cells. **(D)** GO-enrichment analysis of the top ten genes identified in each cell type, from C. Minimum overlap and enrichment are 6 and 1.5, respectively, with a p-value of 0.01. The top 10 GO biological processes are shown. **(E)** RNA expression analysis of *Ifng, Gzma, Prf1, Gzmb, Gzmk,* and *Klrk1* in CD4 and CD8 T cells. Cells were pooled from the ears of five mice for antibody staining and RNA sequencing.

Analysis of T cell and ILC clusters revealed five distinct cell populations, including γδ T cells, ILCs, CD4⁺ T cells, CD8⁺ T cells, and Ki67⁺ proliferating T cells (**Fig. 3C**). We then identified the top 10 genes expressed in these cells from *S. aureus*-treated and Treg-depleted mice and performed GO enrichment analysis. The top three pathways enriched are inflammatory response, granulocyte migration, and positive regulation of immune response (**Fig. 3D and S3B**). We found that among the CD4 and CD8 T cell subsets, cytotoxic and inflammatory genes including *Ifng, Gzma, Gzmb, Gzmk*, and *Prf1* were highly expressed in CD8 T cells compared to CD4 T cells (**Fig. 3E)**. *Il17a* was produced primarily by γδ T cells, with lower expression in CD4 T cells (**Fig. S2C**). These results are consistent with flow data (**Fig. 1D**), indicating that the major IFN-γ and cytotoxic responses are coming from CD8 T cells.

We also observed a significant increase in *Klrk1*, the gene coding for NKG2D, on CD8 T cells (**Fig. 3E**). NKG2D binds to its ligands on stressed or infected cells ^29,30^, leading to increased T cell responses as well as inflammation and cytotoxicity ^31^. This was particularly striking to us, as we had previously reported that NKG2D plays a role in a CD8 T cell-dependent pathology present in mice co-infected with *Leishmania* and lymphocytic choriomeningitis virus ^32^. We analyzed the CITE-seq data to identify stress-related ligands for NKG2D and observed the expression of *Raet1e, H60b*, and *H60c* across different cell types. Notably, H60b was specifically expressed by keratinocytes (**Fig. 3B, S3D**). Given our previous findings demonstrating keratinocyte cell death both *in vivo* and *in vitro* in the context of *S. aureus* and Treg depletion, along with the expression of H60b, these results suggest that NKG2D-expressing CD8 T cells may interact with keratinocytes and mediate inflammatory responses ^33^.

### CD8 T cell-driven inflammation persists independently of perforin

In classical cytotoxic T cell killing, perforin forms pores that enable granzyme entry into target cells and induce cell death^34^. Given the induction of perforin, granzymes, and IFN-γ in CD8 T cells during *S. aureus*-driven pathology **(Fig. 3E)**, we asked whether this inflammatory response depends on perforin-mediated cytolysis^35^. To test this, we used pharmacological perforin inhibition in Treg-deficient mice and adoptive transfer approaches in *Rag1 ko* mice colonized with *S. aureus* (**Fig. 4A**). Unexpectedly, perforin inhibition did not reduce disease as measured by ear thickness **(Fig. 4B)**. Treg-depleted, *S. aureus*-colonized mice treated with a perforin inhibitor developed significantly greater skin inflammation, increased accumulation of CD8 T cells, and elevated frequencies of granzyme– and IFN-γ-producing CD8 T cells **(Fig. 4B-D)**.

**Figure. 4:**
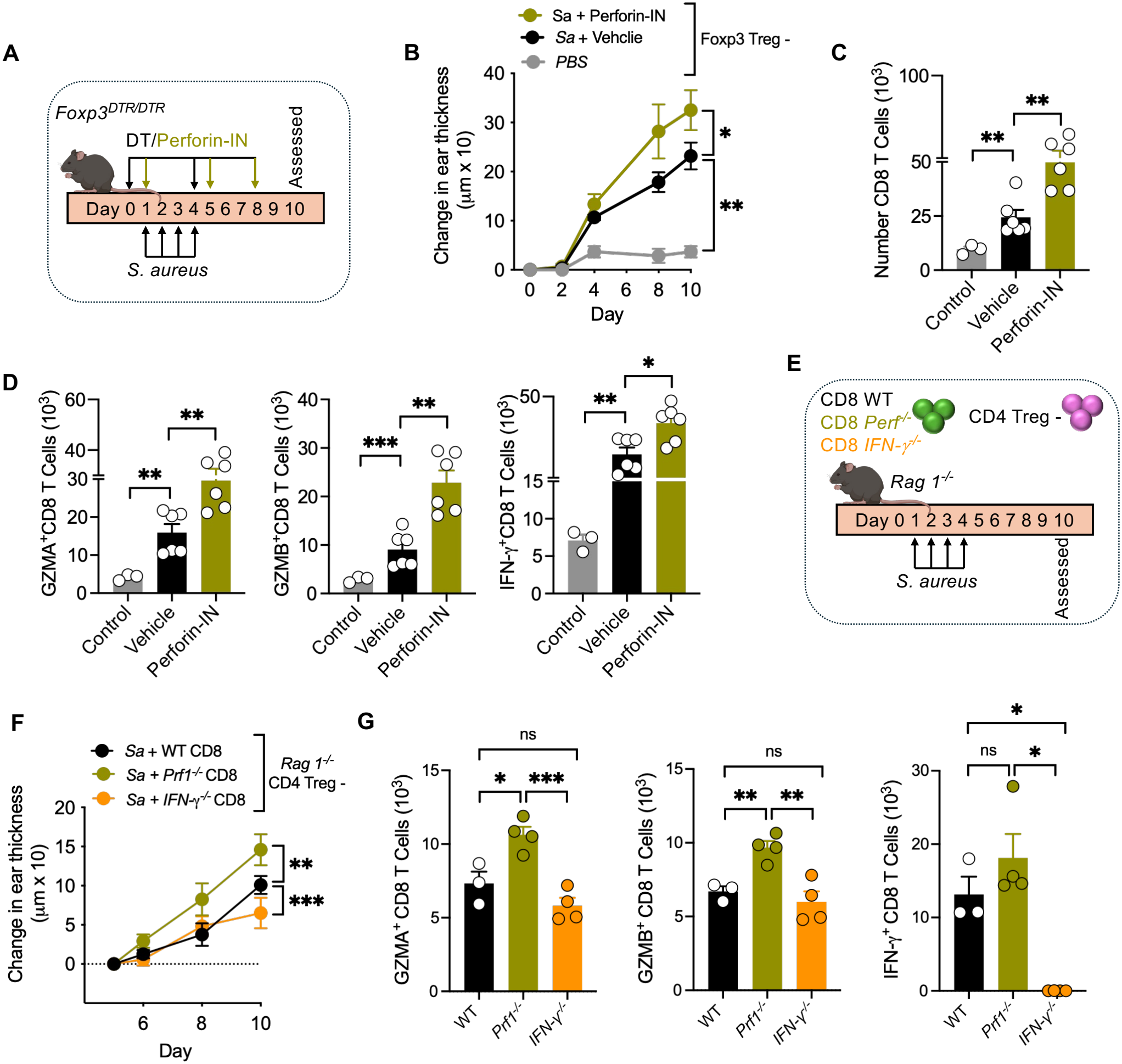
*S. aureus* drives perforin-independent CD8 T cell inflammation. (**A**) *Foxp3^DTR/DTR^* mice were treated topically in uninjured skin with *S. aureus* for 4 days. DT was injected on days 0 and 4; DT treatment led to depletion of Treg cells in *Foxp3^DTR/DTR^* mice (Foxp3 Treg –). Mice were injected with anti-perforin ip at days 1,5 and 8. Mice were killed on day 10 for analysis. **(B)** Assessment of pathology as ear thickness in Foxp3 Treg – mice treated with *S. aureus*, PBS, vehicle, or αPerforin. Mean ± SD from one experiment representative of two with five mice per group. **(C)** Number of CD8 T cells in Foxp3 Treg – mice treated with *S. aureus*, vehicle, or perforin inhibitor. Mean ± SEM from one experiment representative of two with five to six mice per group. **(D)** Number of IFN-γ, GZMA, and GZMB in CD8 T cells in Foxp3 Treg – mice treated with *S. aureus*, vehicle, or perforin inhibitor. Mean ± SEM from one experiment representative of two with five to six mice per group. **(E)** *Rag1^-/-^* mice were transferred with WT CD8, IFNγ^-/-^ CD8, and Perforin^-/-^ CD8 T cells with Foxp3 Treg cell-depleted CD4 T cells from WT mice. Mice were colonized with *S. aureus* for 4 days and killed at day 10 for analysis. **(F)** Assessment of pathology as ear thickness. Mean ± SD from one experiment representative of two with five mice per group. **(G)** Number of GZMA^+^IFNγ^+^ and GZMB^+^IFNγ^+^ CD8 T cells in the skin of *Rag1^-/-^* mice treated with *S. aureus*. Mean ± SEM from one experiment with 3-4 mice. *p < 0.05, **p < 0.01, and ***p < 0.001.

To genetically test the requirement for perforin, we performed adoptive transfer experiments in *Rag1 ko* mice **(Fig. 4E)**. Mice receiving wild-type CD8 T cells together with wild-type CD4 T cells depleted of Foxp3^+^ Tregs developed robust *S. aureus*-driven skin inflammation. In contrast, transfer of IFN-γ-deficient CD8 T cells reduced inflammation, supporting a critical role for CD8-derived IFN-γ in disease. However, mice receiving perforin-deficient CD8 T cells developed even greater inflammation and granzyme production than mice receiving wild-type CD8 T cells **(Fig. 4F,G)**. Together, these findings indicate that perforin is dispensable for *S. aureus*-amplified CD8 T cell-mediated skin pathology. Rather than requiring classical perforin-dependent cytolysis, pathogenic CD8 T cell responses in this setting appear to be driven by inflammatory mechanisms, particularly IFN-γ-associated inflammatory programming.

### NKG2D drives the *S. aureus*-mediated CD8 T cell inflammation

NKG2D is an activating co-receptor highly expressed in CD8 T cells that recognizes stress-induced ligands and enhances CD8 T cell cytokine production and cytotoxic effector responses ^29,36^ **(Fig 3E)**. We therefore tested whether NKG2D blockade attenuates CD8 T cell-mediated skin inflammation. First, we confirmed NKG2D expression on CD8^+^ T cells by flow cytometry and found that CD8 T cells express higher levels of NKG2D compared to CD4 T cells (**Fig. 5A**). Moreover, GZMA and GZMB production was largely restricted to the NKG2D^+^ CD8^+^ T cell population, while IFN-γ expression was observed in both NKG2D^+^ and NKG2D^-^ subsets (**Fig. 5B,C**).

**Figure 5:**
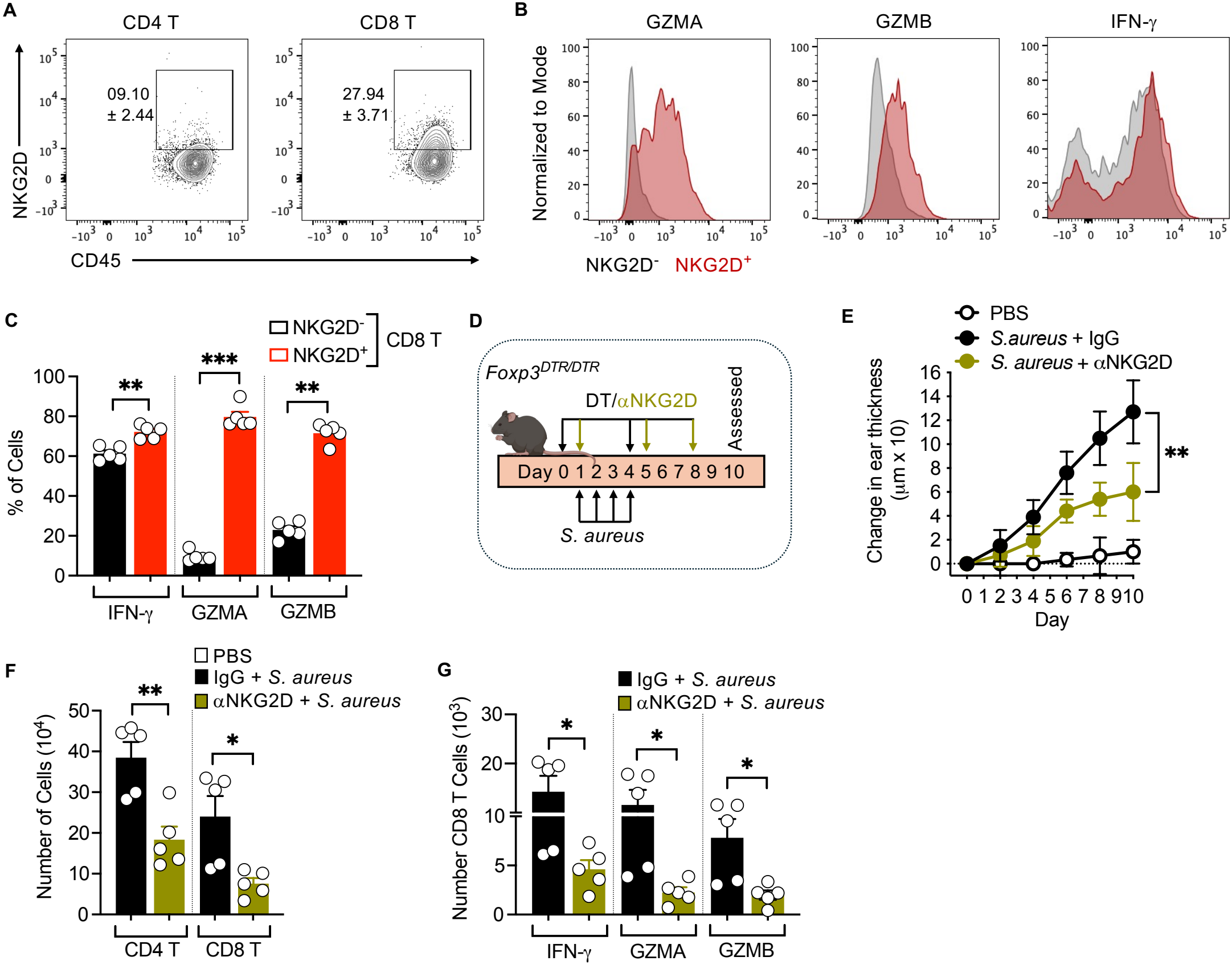
*S. aureus*-driven CD8 T cell inflammation requires NKG2D. *Foxp3^DTR/DTR^* mice were treated topically on uninjured skin with *S. aureus* for 4 days, and on day 10 after the first treatment, mice were euthanized for immune cell analysis. DT was injected at days 0 and 4; DT treatment led to depletion of Treg cells in *Foxp3^DTR/DTR^* mice (Foxp3 Treg –). αNKG2D antibody was injected on days 1, 5, and 8. (**A**) NKG2D expression on CD4 and CD8 T cells in Foxp3 Treg – mice treated with *S. aureus* by flow analysis. Data are from one experiment representative of two experiments with five mice per group. **(B)** GZMA, GZMB, and IFN-γ expression on NKG2D^-^ and NKG2D^+^ CD8 T cells by flow analysis. From one experiment, representative of two experiments with five mice per group. **(C)** Percent of IFN-γ, GZMA, and GZMB producing NKG2D^-^ and NKG2D^+^ CD8 T cells. Mean ± SEM from one experiment, representative of two, with five mice per group. **(D)** *S. aureus* colonization and DT treatment as above. αNKG2D or IgG antibody was injected on days 1, 5, and 8. **(E)** Ear thickness measurement of Foxp3 Treg – mice colonized with *S. aureus* or PBS control and treated with IgG or αNKG2D. Mean ± SD from one experiment, representative of two, with five mice per group. **(F)** Number of CD4 T and CD8 T in the skin of Foxp3 Treg – mice treated with *S. aureus* or PBS control, and treated with IgG or αNKG2D. Mean ± SEM from one experiment, representative of two, with five mice per group. **(G)** Number of CD8 T cells producing IFN-γ, GZMA, and GZMB in the skin of Foxp3 Treg – mice treated with *S. aureus* or PBS control and treated with IgG or αNKG2D. Mean ± SEM from one experiment, representative of two, with five mice per group. *p < 0.05, **p < 0.01, and ***p < 0.001. “ns” denotes not significant. Significant p-values by two-tailed unpaired Student’s t-test with Welch’s correction are indicated in the figure.

Importantly, NKG2D blockade in *S. aureus*-treated and Foxp3 Treg-depleted *Foxp3^DTR/DTR^* mice not only reduced skin inflammation but also significantly decreased the number of CD4 and CD8 T cells in the skin (**Fig. 5D-F**). Furthermore, blocking NKG2D significantly inhibited the number of IFN-γ, GZMA, and GZMB-producing CD8 T cells in the skin (**Fig. 5G**). These results suggest that NKG2D plays a crucial role in mediating CD8-dependent inflammatory and/or co-stimulation of T cells in the skin driven by *S. aureus* colonization.

### Tregs regulate CD8^+^ T cell pathology in *S. aureus*-associated cutaneous leishmaniasis

We previously found that *S. aureus* augments inflammatory pathology during *L. braziliensis* infection, which was enhanced by Foxp3^+^ Treg depletion. ^11^. Based on these findings, we hypothesized that we would observe an increase in inflammatory CD8 T cells in the same model. We treated *Foxp3^DTR/DTR^* mice with DT and *S. aureus* following *L. braziliensis* infection **(Fig. 6A).** Mice infected with *Leishmania* and lacking Treg cells exhibited significantly exacerbated skin pathology upon *S. aureus* treatment compared to Treg-sufficient controls (**Fig. 6B**). This was accompanied by increased infiltration of both myeloid (CD11b^+^) and lymphoid (CD90^+^) cells, including CD4^+^ and CD8^+^ T cells (**Fig. 6C**). We next assessed inflammatory effector molecules and found that Foxp3^+^ Treg cell depletion markedly increased IFN-γ, GZMA and GZMB production by CD8^+^ T cells in *S. aureus*-treated mice following *L. braziliensis* infection **(Fig. 6D,E)**. In addition, in mice infected with *L. braziliensis* and colonized with *S. aureus*, perforin blockade did not reduce inflammation and instead enhanced disease severity and IFN-γ and granzyme production from CD8 T cells in the absence of Tregs **(Fig. 6F-H)**. These findings demonstrate that Treg cell insufficiency amplifies CD8 T cell-driven inflammation and production of IFN-γ and granzyme effectors, independently of perforin, during cutaneous leishmaniasis with *S. aureus* colonization.

**Figure 6:**
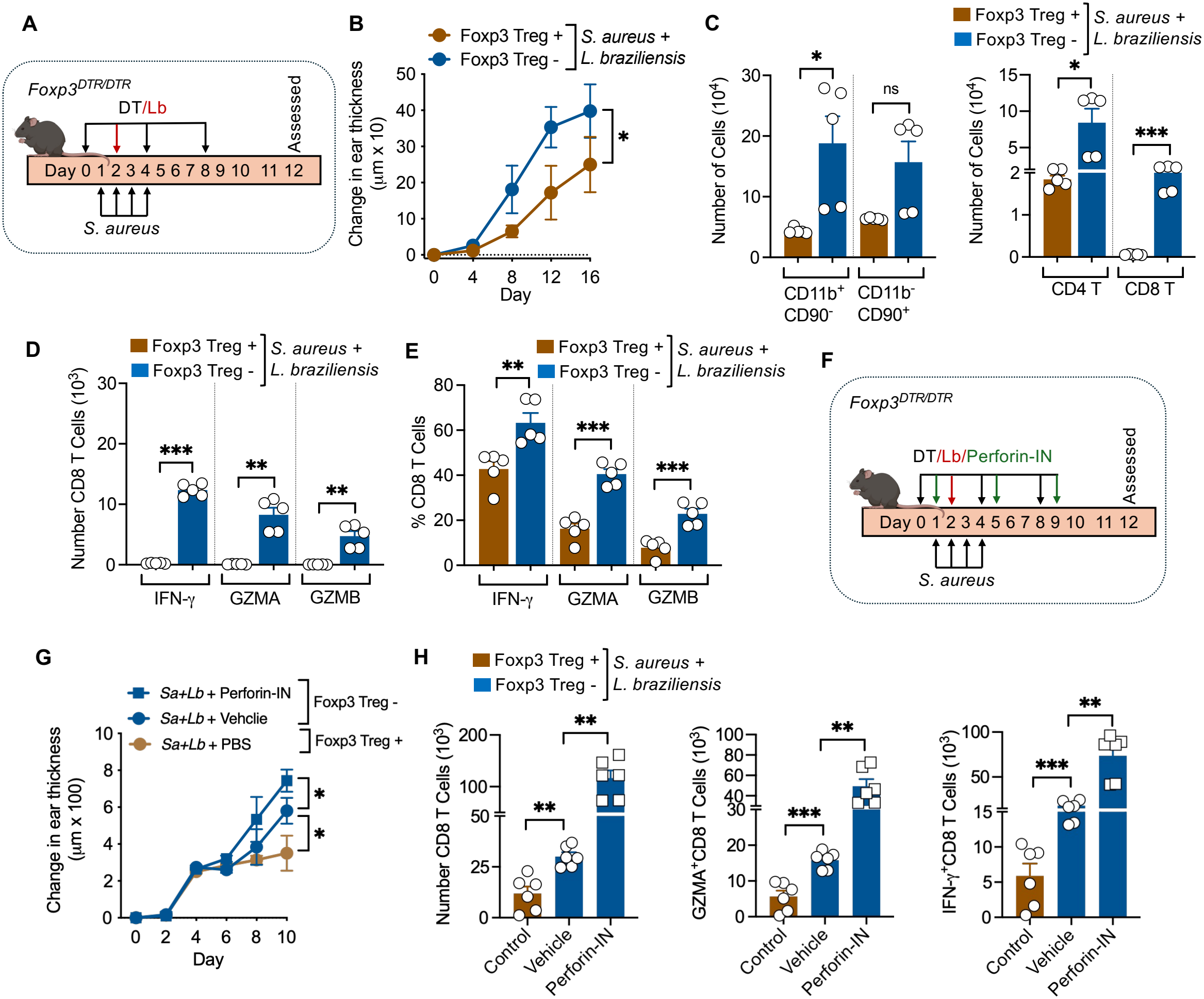
Tregs regulate CD8^+^ T cell pathology in *S. aureus*-associated CL. **(A)** *Foxp3^DTR/DTR^* mice were colonized topically on uninjured skin with *S. aureus* for 4 days, and on day 12 after the first colonization, mice were euthanized for immune cell analysis. Diphtheria toxin (DT) was injected at days 0, 4, and 8; DT treatment led to depletion of Treg cells in *Foxp3^DTR/DTR^* mice (Foxp3 Treg –) but not in WT mice (Foxp3 Treg +). Mice were injected with *L. braziliensis* on day 2. **(B)** Assessment of pathology as ear thickness in Foxp3 Treg – and Foxp3 Treg + mice colonized with *S. aureus* and infected with *L. braziliensis*. Mean ± SD from one experiment representative of two with five mice per group. **(C)** Number of CD11b^+^, CD90^+^, CD4, and CD8 T cells in Foxp3 Treg – and Foxp3 Treg + mice colonized with *S. aureus* and infected with *L. braziliensis*. Mean ± SEM from one experiment representative of two with five mice per group. **(D, E)** Number and percent of IFN-γ, GZMA, and GZMB in CD8 T cells in Foxp3 Treg – and Foxp3 Treg + mice colonized with *S. aureus* and infected with *L. braziliensis*. Mean ± SEM from one experiment representative of two with five mice per group. **(F)** *Foxp3^DTR/DTR^* mice were treated topically in uninjured skin with *S. aureus* for 4 days. DT was injected on days 0, 4, and 8; DT treatment led to depletion of Treg cells in *Foxp3^DTR/DTR^* mice (Foxp3 Treg –). Mice were injected with *L. braziliensis* on day 2. Perforin inhibitor topically applied to the skin on days 1, 5, and 9. On day 12, mice were euthanized for immune cell analysis. **(G)** Assessment of pathology as ear thickness in Foxp3 Treg – and Foxp3 Treg + mice treated with *S. aureus*, *L. braziliensis,* and PBS, vehicle or αPerforin. Mean ± SD from one experiment with six samples per group. **(H)** Number of CD8 T cells and GZMA^+^ and IFN-γ^+^ CD8 T cells in Foxp3 Treg – and Foxp3 Treg + mice treated with *S. aureus*, *L. braziliensis,* and PBS, vehicle, or αPerforin. Mean ± SEM from one experiment with six samples per group. p < 0.05, **p < 0.01, and ***p < 0.001. “ns” denotes not significant. Significant P values by two-tailed unpaired Student’s t test with Welch’s correction.

### *S. aureus*-induced pathology in cutaneous leishmaniasis is NKG2D-dependent

NKG2D signaling mediates inflammatory cytokine and granzyme production and NKG2D blockade reduced pathology in cutaneous leishmaniasis ^24,31,32,37^. In addition, since NKG2D is required for *S. aureus*-induced CD8 T cell inflammation **(Fig. 5)**, we examined whether blocking NKG2D also reduces *S. aureus*-induced pathology in cutaneous leishmaniasis. Consistently, we observed that NKG2D was primarily expressed on CD8^+^ T cells and increased after Treg depletion (**Fig. S4A, B**). GZMA and GZMB production was largely confined to NKG2D^+^ CD8^+^ T cells, whereas IFN-γ was produced at comparable levels by both NKG2D^+^ and NKG2D^-^ subsets (**Fig. S4C**).

Notably, the number of NKG2D^+^ CD8^+^ T cells producing GZMA, GZMB, and IFN-γ was significantly elevated in the absence of Treg cells in *S. aureus*-treated mice following *L. braziliensis* infection compared with mice in which Treg cells were present (**Fig. S4D**).

To determine whether NKG2D signaling mediates *S. aureus*-driven immunopathology in cutaneous leishmaniasis, we treated *Foxp3^DTR/DTR^* mice with *S. aureus* following *L. braziliensis* infection, with or without Treg depletion. A separate group of Treg-depleted mice infected with *L. braziliensis* alone served as a control **(Fig. 7A)**. Consistent with our previous findings, *S. aureus* colonization markedly exacerbated skin pathology in *L. braziliensis-*infected mice, as evidenced by increased skin thickness compared to *L. braziliensis* infection alone. However, anti-NKG2D treatment blocked the increased ear thickness **(Fig. 7B)**. This enhanced pathology in the controls was accompanied by a significant accumulation of both CD4 and CD8 T cells in the skin. Importantly, blockade of NKG2D reduced the infiltration of CD8 T cells **(Fig. 7C)**. In addition, NKG2D blockade reduced the number of CD8 T cells producing IFN-γ, GZMA, and GZMB **(Fig. 7D**).

**Figure 7:**
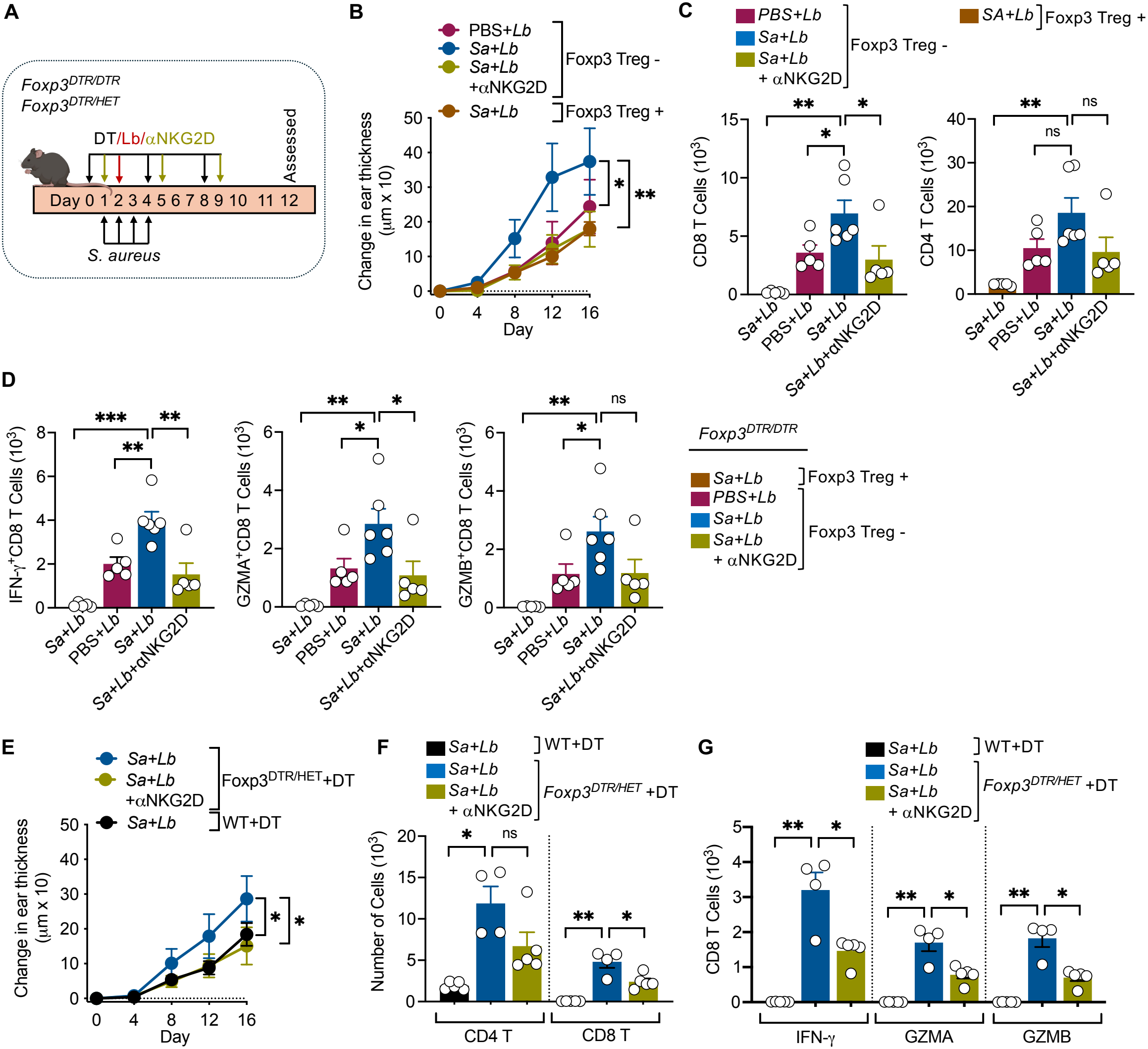
*S. aureus*-driven pathology in CL requires NKG2D. (**A**) *Foxp3^DTR/DTR^* mice were treated topically in uninjured skin with *S. aureus* for 4 days. DT was injected on days 4 and 8; DT treatment led to depletion of Treg cells in *Foxp3^DTR/DTR^* mice (Foxp3 Treg –). Mice were injected with *L. braziliensis* at day 2. On day 12, mice were euthanized for immune cell analysis. **(B)** Assessment of pathology as ear thickness in Foxp3 Treg – and Foxp3 Treg + mice treated with *S. aureus*, *L. braziliensis,* and IgG or αNKG2D. Mean ± SD from one experiment representative of two with five mice per group. **(C)** Number of CD4 and CD8 T cells in Foxp3 Treg – and Foxp3 Treg + mice treated with *S. aureus*, *L. braziliensis,* and IgG or αNKG2D. Mean ± SEM from one experiment representative of two with five to six mice per group. **(D)** Number of IFN-γ, GZMA and GZMB in CD8 T cells in Foxp3 Treg – and Foxp3 Treg + mice treated with *S. aureus*, *L. braziliensis* and IgG or αNKG2D. Mean ± SEM from one experiment representative of two with five to six mice per group. **(E)** Assessment of pathology as ear thickness in *Foxp3^DTR/HET^* and WT mice treated with DT, *S. aureus*, *L. braziliensis,* and IgG or αNKG2D. Mean ± SD from one experiment representative of two with four to five mice per group. **(F)** Number of CD4 and CD8 T cells in *Foxp3^DTR/HET^* and WT mice *Foxp3^DTR/HET^* and WT mice treated with DT, *S. aureus*, *L. braziliensis,* and IgG or αNKG2D. Mean ± SEM from one experiment representative of two with four to five mice per group. **(G)** Number of IFN-γ, GZMA and GZMB in CD8 T cells in *Foxp3^DTR/HET^* and WT mice treated with DT, *S. aureus*, *L. braziliensis* and IgG or αNKG2D. Mean ± SEM from one experiment representative of two with four to five mice per group. *P < 0.05, **P < 0.01, and ***P < 0.001. “ns” denotes not significant. Significant P values by two-tailed unpaired Student’s t test with Welch’s correction are indicated in the figure.

To assess the role of NKG2D in the pathology associated with a partial reduction in Tregs, we utilized *Foxp3^DTR/HET^* mice, in which there was only a 50% reduction in Tregs. Similar to the results above, NKG2D blockade led to smaller *L. braziliensis* lesions (**Fig. 7E).** Furthermore, the increased accumulation of CD4 and CD8 T cells and elevated production of IFN-γ, GZMA, and GZMB by CD8⁺ T cells were reduced in mice treated with anti-NKG2D (**Fig. 7F,G**). Collectively, these findings demonstrate that, in the setting of Treg insufficiency, *S. aureus* promotes NKG2D-dependent CD8 T cell inflammatory responses that exacerbate cutaneous inflammation and tissue pathology during cutaneous leishmaniasis.

## DISCUSSION

Cutaneous leishmaniasis is characterized by chronic skin inflammation, tissue damage, and delayed healing, yet increasing evidence suggests that parasite-driven immunity alone does not fully explain disease severity. *Leishmania* infection disrupts the epithelial barrier and reshapes the local microbial environment, creating conditions in which common skin colonizers such as *S. aureus* can act as potent immunopathological triggers ^11,13,17–19,38^. We previously reported that *S. aureus* colonization of intact, uninjured skin induces an IL-17-dominated response without causing overt pathology ^11^, suggesting that bacteria-induced inflammation is normally restrained by host regulatory mechanisms. However, Treg depletion fundamentally alters this response, shifting *S. aureus*-driven immunity toward IFN-γ-dependent pathology ^11^. Here, we demonstrate that, in the absence of adequate Treg-mediated regulation, *S. aureus* induces CD8 T cells that produce IFN-γ and granzymes and drive cutaneous inflammation and tissue pathology. Importantly, this response is dependent on NKG2D, but not perforin, revealing a distinct mechanism of inflammatory responses of CD8 T cells. Together, these findings identify a pathogenic axis in which *Leishmania*-associated barrier disruption and microbial dysbiosis, coupled with Treg insufficiency, promote perforin-independent activation of inflammatory CD8 T cells that amplify skin pathology.

The nature of the Tregs controlling pathology, including the CD8 T cell responses in this model, remains to be fully characterized. However, our previous studies indicated that they express RORγt and are recruited to the skin following *S. aureus* colonization ^11^.

Interestingly, while tolerance to skin microbes may be initiated in neonates through the generation of bacteria-specific Tregs ^39^, *S. aureus* appears to limit Treg induction during this neonatal window^8,40^. This suggests that the Tregs may instead develop during later exposure to *S. aureus*, although whether they are specific for the bacteria remains unknown.

Colonization of specific pathogen-free mice with human skin microbiota drives the development of antigen-specific CD8 T cells within the skin that produce IL-17A ^41–44^. These microbiota-specific, IL-17A-producing CD8 T cells enhance innate immune defenses against unrelated pathogens and, under certain conditions, can also produce type 2 cytokines ^42–44^. Additionally, this subset of tissue-resident CD8 T cells has been shown to promote wound healing ^43^, underscoring their beneficial role in maintaining skin barrier integrity. However, in the absence of appropriate regulatory control, particularly that provided by Tregs, these CD8 T cell responses can become pathogenic, driving excessive inflammation and tissue damage ^2,10^. Thus, maintaining immune balance in the skin depends on Tregs modulating CD8 T cell responses to microbial cues, revealing a key axis in cutaneous immune regulation.

In our current study, we show that while topical *S. aureus* colonization alone induces minimal CD8 T cell activation in uninjured skin, disruption of Treg-mediated regulation dramatically alters this response. In conditions of Treg insufficiency, *S. aureus* triggers a robust expansion of inflammatory CD8 T cells that co-produce IFN-γ, GZMA, and GZMB, resulting in spontaneous skin inflammation. This inflammatory response is dependent on NKG2D signaling, highlighting a previously unrecognized inflammatory axis driven by microbial dysbiosis and regulatory dysfunction. In addition, to assess the pathological relevance of this mechanism, we used a cutaneous leishmaniasis model and examined the combined impact of *L. braziliensis* infection and *S. aureus* colonization under conditions of Treg insufficiency. Mice depleted of or reduced in Tregs, colonized with *S. aureus,* and infected with *L. braziliensis* exhibited significantly exacerbated lesion pathology, marked by increased CD8 T cell infiltration and elevated granzyme and IFN-γ expression. These findings closely mirror the cytotoxic-inflammatory immune signatures observed in patients with severe disease and poor treatment outcomes ^13,14,17,27^, establishing a functional link between Treg insufficiency, microbial dysbiosis, and CD8 T cell-driven immunopathology in cutaneous leishmaniasis.

Importantly, our findings reveal a previously unrecognized link between pathobionts, such as *S. aureus,* and CD8 T cell-mediated pathology in cutaneous leishmaniasis, highlighting a mechanism distinct from earlier observations centered on granzyme production alone ^23,27^. While cytotoxic CD8 T cells have been shown to exacerbate lesion severity and tissue destruction in *Leishmania*-infected skin ^15,23,27^, our data identify *S. aureus* colonization as an upstream trigger that amplifies CD8 T cell activation, particularly in the context of altered Treg control. This establishes a direct link between pathobiont-driven inflammation and immune-mediated tissue damage in cutaneous leishmaniasis.

Mechanistically, we found that NKG2D signaling plays a central role in this pathogenic response. *S. aureus* colonized, Treg-altered mice exhibited increased expression of NKG2D on CD8 T cells, encoded by *KLRK1,* along with upregulation of its stress-induced ligands in the inflamed skin ^29^. NKG2D, an innate receptor expressed on NK cells and CD8 T cells, binds ligands that are typically upregulated under stress or inflammatory conditions ^29,30^. In CD8 T cells, NKG2D functions as a costimulatory receptor, enhancing TCR signaling and promoting cytotoxicity through the release of perforin and granzymes, while also modulating cytokine production ^30,36^. Notably, blocking NKG2D but not perforin signaling in our model significantly reduced CD8 T cell-driven inflammation, lowered inflammatory cytokine levels, and ameliorated skin pathology, confirming its key role in mediating *S. aureus*-driven inflammation. In addition, NKG2D-dependent perforin promotes CD8 T cell-mediated cytotoxic inflammation, which is associated with delayed lesion resolution ^24,37,45^.

Our data indicate that perforin is not required for *S. aureus*-amplified CD8 T cell-mediated skin pathology. In fact, perforin blockade resulted in increased accumulation of CD8 T cells in the skin and enhanced cutaneous inflammation, suggesting that inhibition of perforin-dependent cytolysis does not suppress disease in this setting.

Rather, loss of perforin activity may promote persistence or compensatory expansion of activated CD8 T cells, thereby amplifying inflammatory pathology. While additional studies will be required to define the mechanisms underlying the enhanced CD8 T cell response in the absence of perforin, our findings suggest that Treg depletion in *S. aureus*-colonized mice alters the mechanism by which CD8 T cells promote pathology, with the dominant effector pathway depending on the inflammatory context. Taken together with our previous findings, these results suggest that pathology is not driven by a single inflammatory pathway. Instead, both cytotoxic and IFN-γ-dependent inflammatory mechanisms may contribute, with the predominant pathogenic program determined by the abundance and functional state of Tregs and the composition of the lesional microbiota. Thus, while perforin-dependent cytotoxicity appears to be the principal driver of pathology in some settings, IFN-γ-mediated inflammation may predominate in others. Consistent with this model, CL patients who fail treatment exhibit increased expression of both cytolytic genes (e.g., *GZMB*) and *IFNG*, together with reduced *FOXP3* expression and *S. aureus* dysbiosis ^11^. Regardless of the relative contribution of each pathway, our findings further underscore the central role of CD8 T cells in promoting pathology during cutaneous leishmaniasis.

While our data clearly show a role for CD8 T cells in promoting pathology associated with *S. aureus*, CD8 T cell depletion did not completely eliminate the inflammatory response, suggesting that other cells may also contribute or support CD8 T cells.

Although neutrophils and macrophages are essential for the early control of *S. aureus*, excessive neutrophil recruitment, degranulation, NET formation, and toxin-driven lysis can amplify tissue injury, particularly in pneumonia and suppurative skin infections ^46^. Macrophages may also contribute to pathology through their dual roles as producers of inflammatory cytokines and potential intracellular niches that sustain bacterial persistence, abscess formation, and chronic inflammation ^47^. In addition, eosinophils may contribute to the inflammatory response in the skin, as *S. aureus* proteases can promote eosinophil-mediated skin inflammation ^48^. Further studies will be required to assess the roles of these and other cell populations in promoting *S. aureus*-induced skin inflammation when Tregs are limiting.

In summary, our findings support a model in which the pathogenic consequences of *S. aureus* dysbiosis in cutaneous leishmaniasis are determined by the abundance of Tregs and CD8 T cells within the lesion microenvironment. Human CL lesions are heterogeneous, and lesions with lower *FOXP3* expression and reduced Treg-associated signatures show increased *S. aureus* enrichment together with heightened cytotoxic and inflammatory immune programs. Our mechanistic studies support this model by demonstrating that when Treg numbers are sufficient, *S. aureus*-induced inflammation remains restrained. In contrast, reduced Treg abundance permits *S. aureus* to amplify pathogenic CD8 T cell responses characterized by NKG2D expression, granzyme production, and IFN-γ. Together, these findings link microbial dysbiosis, reduced Treg abundance, and lesion severity in cutaneous leishmaniasis and identify an *S. aureus*-NKG2D-CD8 T cell axis as a key driver of inflammatory skin pathology.

## MATERIAL AND METHODS

### Study design

This study aimed to investigate the role of *S. aureus* in eliciting cytotoxic and inflammatory immune responses in the skin, particularly in the context of Treg cell insufficiency. To address this, we utilized a clinical *S. aureus* isolate derived from patients with *Leishmania braziliensis* infection ^13^ and employed a multidisciplinary approach that combined cellular and molecular immunology, microbiology, and bioinformatics. Our experimental workflow included flow cytometry, qPCR, cytokine profiling, in vitro cell culture, and CITE-seq, as well as bacterial and parasite culture and murine infection models. Details regarding sample sizes, replicates, and statistical analyses are provided in the corresponding figure legends.

### Mice and ethical statement

Age-matched male or female wild-type C57BL/6 mice were purchased from Charles River Laboratories or from Jackson Laboratory. *Foxp3DTR (B6.129(Cg)Foxp3^tm3 (DTR/GFP)Ayr^/J*; strain-016958), *Prf1^tm1Sdz^/J* (strain-002407) and *Rag1^tm1Mom^/J* (strain-002216) mice were purchased from The Jackson Laboratory. Littermates were used as controls for the Foxp3-DTR mice. All mice were maintained in specific pathogen-free facilities at the University of Pennsylvania. Mice were randomly assigned to experimental groups, were 6-8 wk old at the start of the experiment, and were age-matched within each experiment. All animal procedures were conducted in compliance with the Guide for the Care and Use of Laboratory Animals (National Institutes of Health) and were approved by the Institutional Animal Care and Use Committee (IACUC) at the University of Pennsylvania (Animal Welfare Assurance Number D16-00045, A3079-01). This study adhered to the ethical principles outlined in the Declaration of Helsinki and was performed in accordance with institutional and local ethical guidelines.

### *Staphylococcus aureus* colonization and CFU quantification

A *Staphylococcus aureus* isolate (strain CLSA50)from *L. braziliensis* patients was used as described^11,17^. For colonization, *S. aureus* was cultured in TSB for 24 h at 37°C in a shaking incubator. After centrifugation, bacterial pellets were suspended in TSB. Mice were topically associated by applying up to 300 μl of suspended bacteria (10^8^-10^9^ CFUs) to the ears and back of the mouse using sterile cotton swabs, every day for a total of 4 days to colonize mice. For *S. aureus* quantification, serially diluted samples were plated on CHROMagar *S. aureus* selective medium plates and incubated overnight at 37°C.

### Diphtheria toxin treatment

To deplete Foxp3^+^ Tregs, *Foxp3^DTR/DTR^* mice were treated with diphtheria toxin (DT). Mice were injected with 15 ng/g body weight on day 0, then on days 4 and 8, to transiently deplete Foxp3^+^ Treg cells. On day 10, mice were killed to harvest the tissue for analysis. To generate the female heterozygous *Foxp3^DTR/WT^-het* mice, *Foxp3^DTR/DTR^* female mice were crossed with BL6-WT male mice. To chronically reduce the Foxp3^+^ Tregs, female *Foxp3^DTR/WT^-het* mice were injected with 15 ng/g body weight as above.

### Blockade of NKG2D and perforin

Foxp3 Treg-depleted *Foxp3^DTR/DTR^* or *Foxp3^DTR/WT^-het* mice were injected i.p. with 500 μg anti-NKG2D antibody (HMG2D; BioXCell). Mouse IgG1 was used as an isotype control (MOPC-21; BioXcell). Mice were injected with anti-NKG2D or IgG on days 1, 5, and 8. Perforin inhibitor (Perforin-IN-2, MCE MedChemExpress, HY-160214)^35,49^ was injected (80-160 mg/kg, ip, single dose) in Treg-depleted and *S. aureus*-colonized *Foxp3^DTR/DTR^* mice. In *L. brazilensis*-infected and *S. aureus*-colonized Treg-depleted mice, skin was topically treated with a perforin inhibitor as described before^27^.

### Depletion of CD8 T cells

*Foxp3^DTR/DTR^ and Foxp3^DTR/WT^-het* mice were colonized topically in uninjured skin with *S. aureus* for 4 days as described above. Diphtheria toxin was injected on days 0, 4, and 8. Anti-CD8α antibody (53-6.7; BioXCell) was injected on days 1, 5, and 8 to deplete CD8 T cells. The depletion of CD8 T cells in the skin was monitored by flow cytometry.

### L. braziliensis infection

*Leishmania braziliensis* parasites (strain MHOM/BR/01/BA788) were grown in Schneider’s Drosophila medium (Gibco BRL) supplemented with 20% heat-inactivated fetal bovine serum (FBS; Invitrogen) and 2 mM L-glutamine for 5-7 d. The infectious metacyclic promastigotes of *L. braziliensis* were isolated by Ficoll (Sigma-Aldrich) density gradient centrifugation. Mice were inoculated intradermally in the ear with 20 μl PBS containing 1 × 10^6^ *L. braziliensis* parasites. Lesion development was monitored by measuring the thickness of the ear.

### Adoptive transfer into *Rag1 ko* mice

To determine the relative contributions of perforin and IFN-γ to CD8 T cell-mediated cytotoxic inflammatory responses, adoptive transfer experiments were performed using *Rag1^-/-^* recipient mice {REF Nanda 2013}. CD8 T cells were isolated from the spleens of WT, perforin-deficient, or IFN-γ-deficient donor mice. In parallel, CD4⁺ T cells were isolated from the spleens of Treg-depleted Foxp3-DTR donor mice and co-transferred with the indicated CD8 T cell populations into *Rag1^-/-^* recipients. CD4^+^ and CD8^+^ T cells were enriched using STEMCELL Technologies magnetic negative-selection isolation kits and column-based separation according to the manufacturer’s instructions. For each recipient, cells recovered from one donor spleen were resuspended in 100 µL sterile PBS and transferred by retro-orbital intravenous injection into *Rag1^-/-^* mice. Following adoptive transfer, recipient mice were topically colonized with *S. aureus* for 4 consecutive days, as described above. Mice were euthanized on day 10 after colonization for downstream analysis of skin inflammation, CD8 T cell activation, IFN-γ production, cytotoxic mediator expression, and tissue pathology.

### Tissue processing and flow cytometry analysis

To prepare single-cell suspensions, ventral and dorsal sheets of the ear were separated from the cartilage and incubated for 90 min in a CO2 incubator at 37°C in a 1 ml volume of RPMI 1640 (Invitrogen) containing 0.25 mg/ml liberase TL (Roche Diagnostics). The digested ears were passed through a 3 ml syringe to make a single-cell suspension.

After disruption with a syringe, the reaction was stopped by adding cold 1 ml FACS buffer containing 2% FBS and 0.5 mM EDTA. The lymph nodes were mechanically disrupted using a syringe plunger in cold FACS buffer. The cells were filtered through 70-μm nylon mesh and washed in FACS buffer at 1,500 rpm for 5 min. Cells were suspended in FACS buffer for further analysis.

### Surface and intracellular staining for flow cytometry

For surface staining, the following antibodies were used at 1:100 dilutions in FACS buffer according to the manufacturer’s specifications. CD45 (30-F11; eBiosciences), CD3 (17A2; eBiosciences), CD90.2 (53-2.1; eBiosciences), γδTCR (GL3; eBiosciences), βTCR (H57-597; eBiosciences), CD4 (RM4-5; BioLegend), CD8β (YTS5167.7; eBiosciences), CD11b (M1/70; eBiosciences), Ly6G (1A8; eBiosciences), Ly6C (AL-21; BD Pharmingen), NKG2D (HMG2D; BioLegend). For intracellular cytokine staining, cells were incubated for 4 hours with the leukocyte-activating cocktail (BD Biosciences) in DMEM medium (Invitrogen) at 37 °C in a CO2 incubator. After activation, cells were washed with FACS buffer at 1,500 rpm for 5 min. Following surface staining, the cells were fixed for 60 minutes and then permeabilized using the BD Cytofix/Cytoperm Plus Kit (BD Biosciences). Subsequently, permeabilized cells were stained for 45 minutes with anti-IL-17A (TC11-18H10; BD Pharmingen), anti-IFN-γ (XMG 1.2; eBiosciences), IL-10 (JES5-16E3; BD Pharmingen), GZMA (GZA-3G8.5; Invitrogen), and GZMB (GB11; Invitrogen). To stain for Foxp3 (FJK-16S; eBiosciences), after surface staining, cells were fixed for 90 minutes and then permeabilized using the Foxp3/transcription factor staining kit (eBiosciences) according to the manufacturer’s instructions. For counting the cells, AccuCount Fluorescent particles (Spherotech) were used. The stained cells were run on an FACSymphony™ A3 flow cytometer (BD Biosciences), and the acquired data were analyzed using FlowJo software (Tree Star).

### Cellular indexing of transcriptomes and epitopes (CITE)-sequencing

To investigate immune cell heterogeneity in *Foxp3^DTR/DTR^* mice following Foxp3⁺ Tregs depletion and *S. aureus* colonization, we performed CITE-seq (Cellular Indexing of Transcriptomes and Epitopes by sequencing) on single-cell suspensions derived from mouse ear skin. Ear skin was excised, subcutaneous fat removed, and tissues were minced and enzymatically dissociated using LiberaseTL and DNase I and incubated for 60 minutes at 37°C in a CO2 incubator. Following filtration, viable single cells were incubated with an Fc receptor-blocking antibody and stained with a panel of oligo-conjugated antibodies (TotalSeq A; BioLegend) targeting key surface markers. Single-cell suspensions were sorted and loaded into the 10x Genomics Chromium system for single-cell encapsulation and barcoding. Gene expression and antibody-derived tag (ADT) libraries were generated using the 10x Single Cell 3′ Feature Barcoding protocol and sequenced at a depth sufficient for integrated transcriptomic and proteomic analysis. This approach enabled high-resolution profiling of immune cell subsets and surface protein expression within the skin microenvironment. Fastq alignment, cell processing, and construction of cell-by-gene count matrices were performed using the 10X Genomics Cell Ranger (version 7.1.0) pipeline and the mouse mm10 reference genome. Filtered Cell Ranger count output was analyzed using R (version 4.5.0) where minimum and/or maximum thresholds for mitochondrial reads, total transcripts, and gene counts were set to exclude cells of low quality. Seurat (version 5.0.0+) was utilized for data normalization, integration and variable feature identification of scRNA data.

Weighted nearest neighbor analysis incorporating integrated RNA and ADT data, subsequent UMAP dimensional reduction, and cell clustering were performed.

Annotations were assigned using SingleR (version 2.11.10) and further refined manually. For enhanced visualization, nearest neighbor analysis, dimensional reduction, and clustering were performed separately on a subset of the data containing T cells and ILCs. Marker genes associated with annotated cell populations were defined using the Wilcoxon rank-sum statistical test implemented with Seurat.

## Data availability

The data supporting the findings of this study are presented in the main figures and supplementary materials. Additional data are available from the corresponding authors upon reasonable request. All relevant datasets will be deposited in appropriate publicly accessible repositories, with accession numbers provided upon availability.

## Acknowledgements

We thank Camila Farias Amorim for her initial assistance with data analysis, Victoria M. Lovins for her technical assistance in conducting experiments, and other laboratory members for their contributions to day-to-day laboratory activities.

## Author Contributions

T.P.S. conceived and designed the study, performed experiments, analyzed and interpreted the data, and wrote the original manuscript. P.S. and E.G. contributed to study conception, secured funding, and reviewed and edited the manuscript. A.H. and D.P.B. performed bioinformatics analyses. C.G.L. and A.Z. conducted experiments. All authors reviewed and approved the final manuscript.

## FIGURE LEGENDS

**Figure S1: Gating strategy to identify the cells after *S. aureus* colonization. (A)** B6 wild-type (WT) mice were treated topically in uninjured skin with *S. aureus* for 4 days, and at day 10 from the first treatment, mice were euthanized for immune cell analysis. **(B)** Gating strategy to identify the IL-17A, IFN-γ, GZMA, and GZMB from CD90^+^ cells treated with *S. aureus* or PBS control. Flow plots representative of two experiments. Numbers within the gates represent mean ± SEM from one experiment, representative of two, with four to five mice per group.

**Figure S2: Gating strategy to identify the CD4 and CD8 T cells after *S. aureus* colonization and DT treatment. (A)** DT-treated and non-treated *Foxp3^DTR/DTR^* mice were colonized with *S. aureus*, and a single-cell suspension was made for flow cytometry. **(B)** Gating strategy to identify the CD4 and CD8 T cells producing IFN-γ, GZMA, and GZMB in DT-treated and non-treated *Foxp3^DTR/DTR^* mice colonized with *S. aureus*. Flow plots representative of more than two experiments. Numbers within the gates represent the percentage of cells within the gates.

**Figure S3: CITE-seq analysis of skin cells.** DT-treated *Foxp3^DTR/DTR^* mice were treated with *S. aureus* (DTSa) or PBS (DT), and a single-cell suspension was made for antibody staining and single-cell sequencing using 10X Genomics. **(A)** Cell numbers of different clusters in DT and DTSa mice identified by UMAP clustering. **(B)** Top 10 genes identified in T cells and ILCs clusters as in A. **(C)** Expression analysis of *Ifng, Gzma, Gzmb, Gzmk,* and *Il17a* in T cells and ILCs clusters. **(D)** Expression of Raetle and H60b in the clusters as in A. Cells were pooled from the ears of five mice for antibody staining and RNA-sequencing.

**Figure S4: NKG2D is linked to *S. aureus*-induced inflammation in CL.** *Foxp3^DTR/DTR^* mice were treated topically in uninjured skin with *S. aureus* for 4 days. Diphtheria toxin (DT) was injected at days 4 and 8; DT treatment led to depletion of Treg cells in *Foxp3^DTR/DTR^* mice (Foxp3 Treg –). Mice were injected with *L. braziliensis* at day 2. On day 12, mice were euthanized for immune cell analysis. **(A)** NKG2D expression in CD4 and CD8 T cells of Foxp3 Treg + and Foxp3 Treg – mice. Flow plots representative of two experiments. Numbers represent the percent of cells within the gates. (**B**) Number of NKG2D-expressing CD4 and CD8 T cells in *S. aureus-* and *L. braziliensis*-treated mice of Foxp3 Treg + and Foxp3 Treg – mice. Mean ± SEM from one experiment representative of two with five mice per group. (**C**) Expression of GZMA, GZMB and IFN-γ in NKG2D^-^ and NKG2D^+^ CD8 T cells in Foxp3 Treg – mice treated with *S. aureus* and infected with *L. braziliensis*. Flow plots representative of two experiments. **(D)** Number of NKG2D^+^ CD8^+^ T cells expressing GZMA, GZMB, and IFN-γ in Foxp3 Treg + and Foxp3 Treg – mice treated with *S. aureus* and infected with *L. braziliensis*. Mean ± SEM from one experiment representative of two with five mice per group. *P < 0.05, **P < 0.01, and ***P < 0.001. “ns” denotes not significant. Significant P values by two-tailed unpaired Student’s t test with Welch’s correction are indicated in the figure.

