## Supplementary figures and images for "Regulatory T cell insufficiency licenses CD8^+^ T cell-mediated skin inflammation during *Staphylococcus aureus* colonization"

### Supplementary Figures

#### Fig. S1

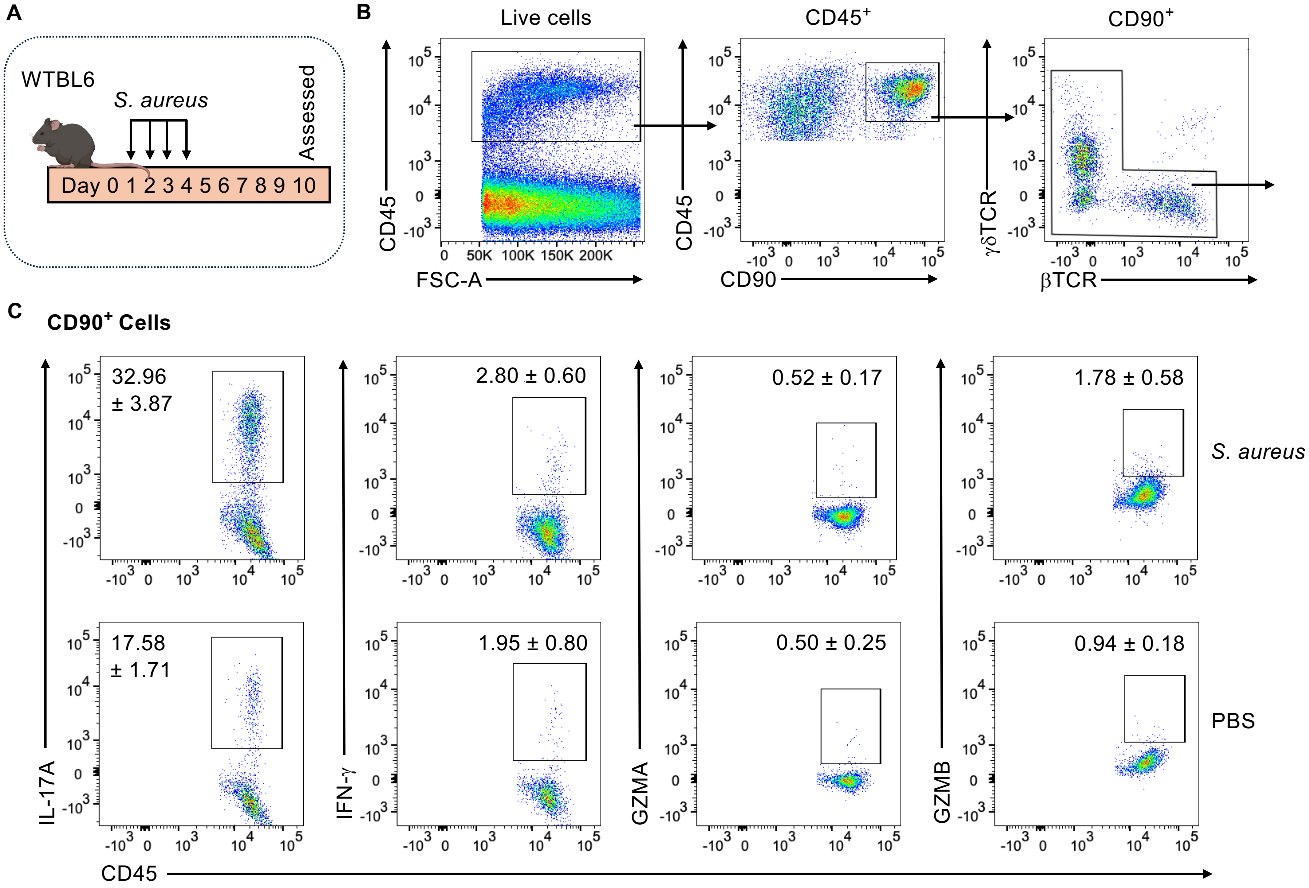

A
WTBL6
*S. aureus*
Assessed
Day 0 1 2 3 4 5 6 7 8 9 10

B
Live cells
CD45
$10^5$
$10^4$
$10^3$
0
$-10^3$
0 50K 100K 150K 200K
FSC-A

$CD45^+$
CD45
$10^5$
$10^4$
$10^3$
0
$-10^3$
$-10^3$ 0 $10^3$ $10^4$ $10^5$
CD90

$CD90^+$
γδTCR
$10^5$
$10^4$
$10^3$
0
$-10^3$
$-10^3$ 0 $10^3$ $10^4$ $10^5$
βTCR

C
**$CD90^+$ Cells**
*S. aureus*
IL-17A
32.96 ± 3.87
$10^5$
$10^4$
$10^3$
0
$-10^3$
$-10^3$ 0 $10^3$ $10^4$ $10^5$
IFN-γ
2.80 ± 0.60
$10^5$
$10^4$
$10^3$
0
$-10^3$
$-10^3$ 0 $10^3$ $10^4$ $10^5$
GZMA
0.52 ± 0.17
$10^5$
$10^4$
$10^3$
0
$-10^3$
$-10^3$ 0 $10^3$ $10^4$ $10^5$
GZMB
1.78 ± 0.58
$10^5$
$10^4$
$10^3$
0
$-10^3$
$-10^3$ 0 $10^3$ $10^4$ $10^5$

PBS
17.58 ± 1.71
$10^5$
$10^4$
$10^3$
0
$-10^3$
$-10^3$ 0 $10^3$ $10^4$ $10^5$
1.95 ± 0.80
$10^5$
$10^4$
$10^3$
0
$-10^3$
$-10^3$ 0 $10^3$ $10^4$ $10^5$
0.50 ± 0.25
$10^5$
$10^4$
$10^3$
0
$-10^3$
$-10^3$ 0 $10^3$ $10^4$ $10^5$
0.94 ± 0.18
$10^5$
$10^4$
$10^3$
0
$-10^3$
$-10^3$ 0 $10^3$ $10^4$ $10^5$
CD45

#### Fig. S2

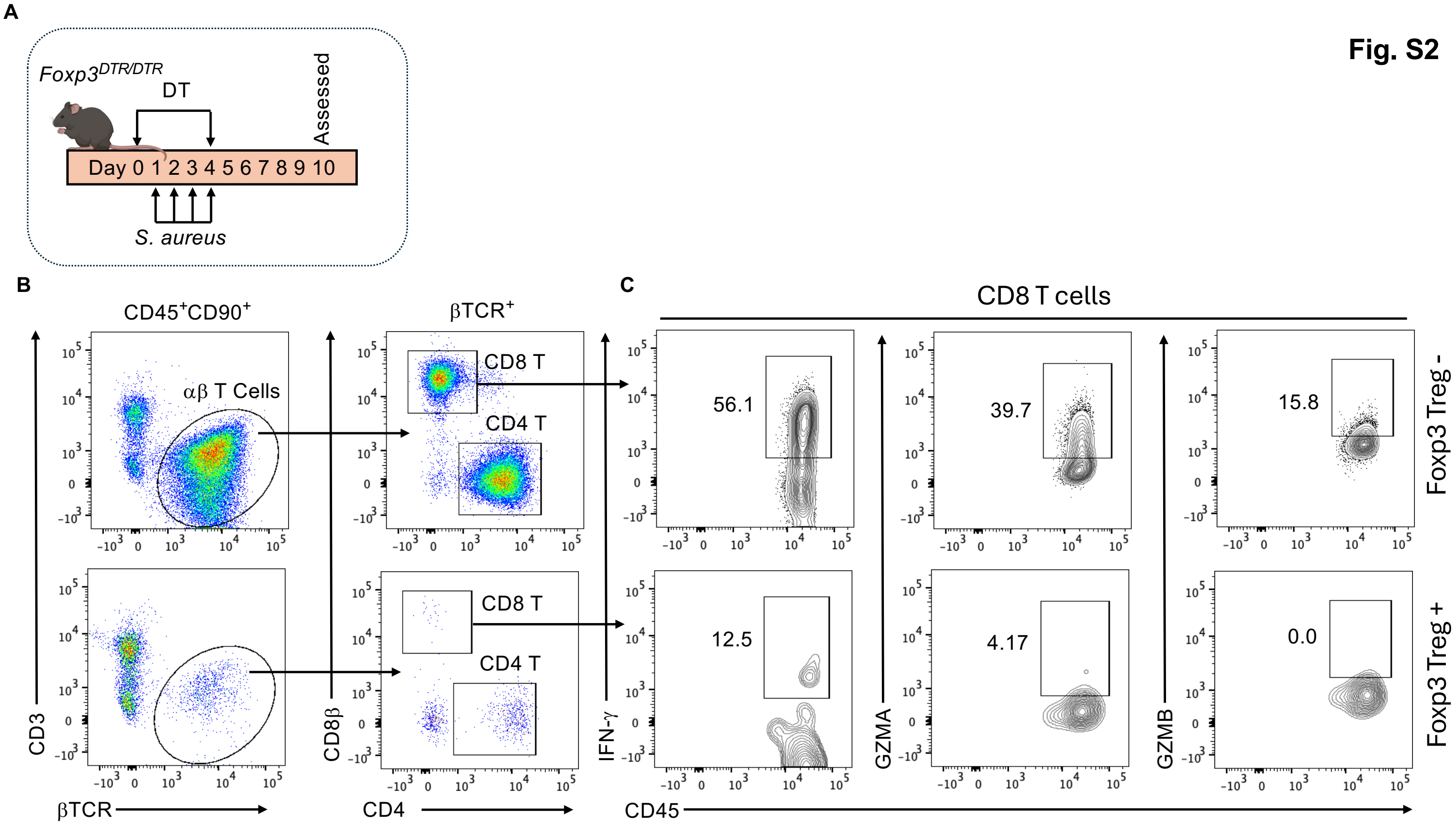

A
$Foxp3^{DTR/DTR}$
DT
Assessed
Day 0 1 2 3 4 5 6 7 8 9 10
*S. aureus*
B
$CD45^+CD90^+$
αβ T Cells
$\beta TCR^+$
CD8 T
CD4 T
CD8 T
CD4 T
CD3
βTCR
CD8β
CD4
$-10^3$ 0 $10^3$ $10^4$ $10^5$
C
CD8 T cells
56.1
39.7
15.8
Foxp3 Treg -
12.5
4.17
0.0
Foxp3 Treg +
IFN-γ
GZMA
GZMB
CD45
$-10^3$ 0 $10^3$ $10^4$ $10^5$

**Fig. S3**

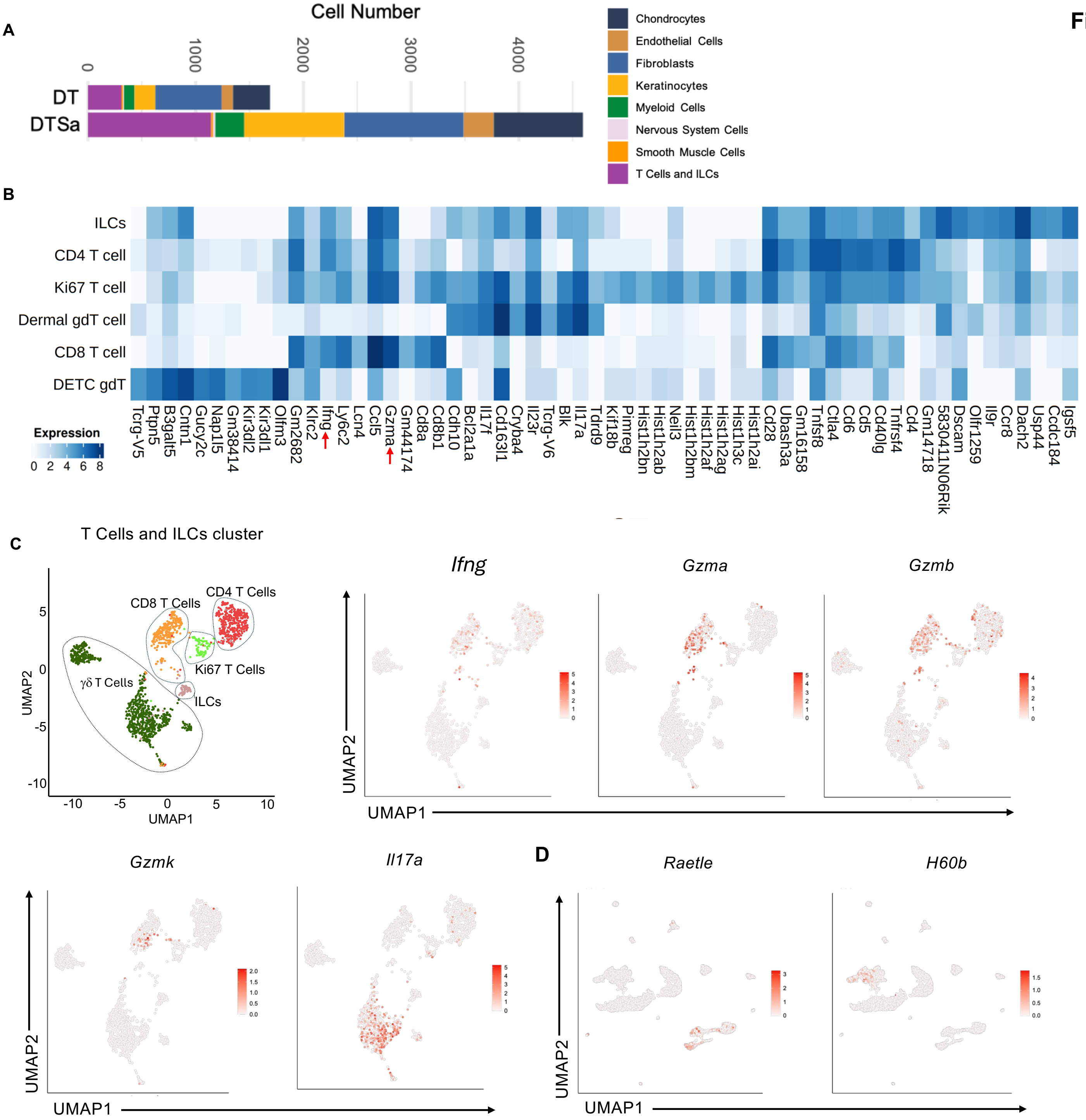

A
Cell Number
0
1000
2000
3000
4000
DT
DTSa
Chondrocytes
Endothelial Cells
Fibroblasts
Keratinocytes
Myeloid Cells
Nervous System Cells
Smooth Muscle Cells
T Cells and ILCs
B
ILCs
CD4 T cell
Ki67 T cell
Dermal gdT cell
CD8 T cell
DETC gdT
Tcrg-V5
Ptpn5
B3galt5
Cntn1
Gucy2c
Nap1l5
Gm38414
Kir3dl2
Kir3dl1
Olfm3
Gm2682
Klrc2
Ifng
Ly6c2
Lcn4
Ccl5
Gzma
Gm44174
Cd8a
Cd8b1
Cdh10
Bcl2a1a
Il17f
Cd163l1
Cryba4
Il23r
Tcrg-V6
Blk
Il17a
Tdrd9
Kif18b
Pimreg
Hist1h2bn
Hist1h2ab
Neil3
Hist1h2bm
Hist1h2af
Hist1h2ag
Hist1h3c
Hist1h2ai
Cd28
Ubash3a
Gm16158
Tnfsf8
Ctla4
Cd6
Cd5
Cd40lg
Tnfrsf4
Cd4
Gm14718
5830411N06Rik
Dscam
Olfr1259
Il9r
Ccr8
Dach2
Usp44
Ccdc184
Igsf5
Expression
0 2 4 6 8
C
T Cells and ILCs cluster
CD4 T Cells
CD8 T Cells
Ki67 T Cells
γδ T Cells
ILCs
UMAP2
5
0
-5
-10
UMAP1
-10 -5 0 5 10
*Ifng*
5 4 3 2 1 0
*Gzma*
5 4 3 2 1 0
*Gzmb*
4 3 2 1 0
UMAP2
UMAP1
*Gzmk*
2.0 1.5 1.0 0.5 0.0
*Il17a*
5 4 3 2 1 0
UMAP2
UMAP1
D
*Raetle*
3 2 1 0
*H60b*
1.5 1.0 0.5 0.0
UMAP2
UMAP1

#### Fig. S4

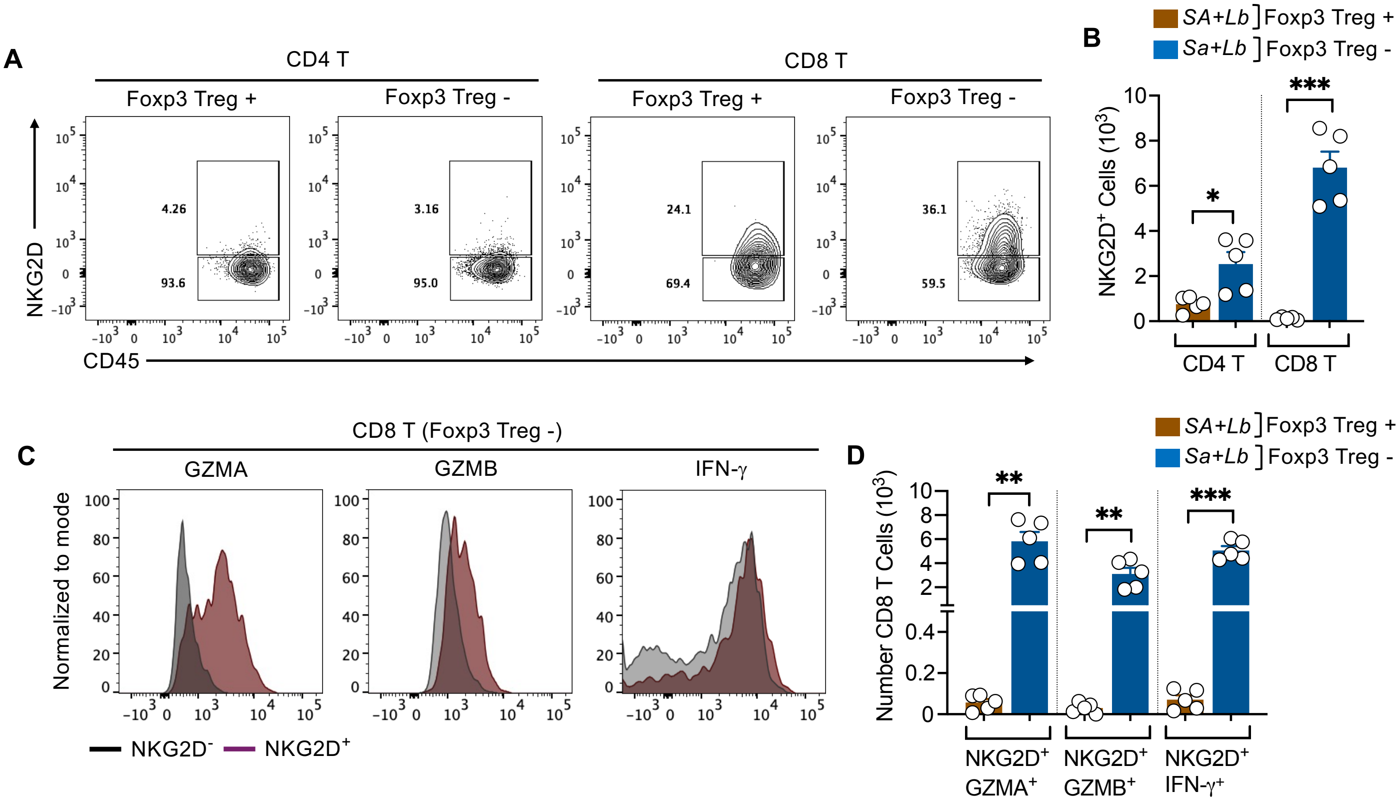

A
CD4 T
Foxp3 Treg +
Foxp3 Treg -
CD8 T
Foxp3 Treg +
Foxp3 Treg -
NKG2D
CD45
$10^5$
$10^4$
$10^3$
0
$-10^3$
$-10^3$ 0 $10^3$ $10^4$ $10^5$
4.26
93.6
3.16
95.0
24.1
69.4
36.1
59.5
B
*SA+Lb*] Foxp3 Treg +
*Sa+Lb*] Foxp3 Treg -
$NKG2D^+$ Cells ($10^3$)
10
8
6
4
2
0
*
***
CD4 T
CD8 T
C
CD8 T (Foxp3 Treg -)
GZMA
GZMB
IFN-γ
Normalized to mode
100
80
60
40
20
0
$-10^3$ 0 $10^3$ $10^4$ $10^5$
$NKG2D^-$
$NKG2D^+$
D
*SA+Lb*] Foxp3 Treg +
*Sa+Lb*] Foxp3 Treg -
Number CD8 T Cells ($10^3$)
10
8
6
4
2
0.4
0.2
0
**
**
***
$NKG2D^+$ $GZMA^+$
$NKG2D^+$ $GZMB^+$
$NKG2D^+$ $IFN\text{-}\gamma^+$
